# Deficiency of MCM replicative helicase components perturbs gametogenesis in mice

**DOI:** 10.64898/2026.11.30.770225

**Authors:** Yiwen Qin, Vertika Singh, John C. Schimenti

## Abstract

In the germline, replication of the genome must occur with precision to have efficient gamete production and to minimize transmission of mutations to progeny. Although much is known about regulation of DNA replication in mitosis and how cells respond to defects in this process, this is not the case for pre-meiotic replication - the last round of DNA replication before meiotic entry. Key players in DNA replication control are the ‘licensing’’ factors MCM2-7 that load onto origins of replication in the G1 phase of the cell cycle, and form the key enzymatic component of the replicative DNA helicase. We report that mice homozygous for the *Mcm4^Chaos3^* hypomorphic allele that destabilizes the MCM2-7 helicase causes primary ovarian insufficiency, oligospermia, and meiotic abnormalities suggestive of defects in premeiotic replication that contribute to meiocyte loss.

## INTRODUCTION

In mice, primordial germ cells (PGCs) are first apparent as a small cluster of cells in the epiblast of 6-6.5 day old embryos [1]. Upon completing a migration to the genital ridges at ∼E10.5, PGCs proliferate rapidly to a population of ∼25,000 by E13.5 [2]. After this point, only male germ cells maintain their proliferative capacity as “prospermatogonia” (a.k.a. gonocytes), but they do not resume extensive mitotic expansion until after birth to constitute the spermatogonial stem cell pool [3].

Throughout adulthood, cohorts of spermatogonia coordinately proliferate (and self-renew) mitotically in regions of seminiferous tubules before entering and completing meiosis - an elaborate process in which meiocytes perform crucial steps including recombination and pairing of homologous chromosomes - to produce haploid spermatids that subsequently undergo spermiogenesis (morphological differentiation into spermatozoa). In females, oogonia immediately enter meiosis but arrest before the first meiotic division until recruited for maturation and ovulation. The prophase I arrested oocytes constitute the “ovarian reserve” in adults, and they reside in what are called primordial follicles.

Safeguarding the genetic integrity of germ cells is crucial. Mutations that arise at any stage of germline development can be transmitted to offspring and potentially compromise their health and viability. Consequently, mechanisms have evolved such that the germline mutation rate is far lower (up to 100-fold) than in somatic cells in both mice and humans [4]. The low mutational load in germ cells is attributable to robust DNA damage responses including high DNA repair fidelity and checkpoints that respond to endogenous and exogenous sources of DNA damage, coupled with high sensitivity to disruptions in genome integrity that trigger elimination rather than mutation propagation [5–9].

Most studies of the DNA damage response (DDR) in the germline focus on repair of double strand breaks (DSBs) during meiosis, which are genetically induced to initiate homologous recombination repair (HRR) that drives homologous chromosome synapsis and proper chromosome segregation at the first meiotic division [10]. Failure to repair the several hundred programmed DSBs, or to complete pairing and synapsis of chromosome homologs triggers checkpoint-mediated elimination involving proteins such as ATR, HORMAD1, BRCA1, CHEK2, TRP53 and TAp63 [7, 11–14]. However, in most cell types, the greatest source of mutations is errors in DNA replication. Eukaryotic cells are vulnerable to replication stress (RS), a source of genomic instability caused by intrinsic defects in the replication machinery, or persistent challenges to DNA replication such as DNA crosslinks, adducts, or insufficient dNTP pools, all of which can lead to stalled or collapsed DNA replication forks. If unresolved, replication stress can lead to DNA breaks, chromosomal aberrations, and cell cycle checkpoint activation [15]. In the germline, DNA replication occurs at all stages prior to meiotic entry. Recruitment of fork stabilization and repair proteins such as the Fanconi Anemia (FA) complex of proteins [16, 17] are important for resolving replication challenges to enable restart or repair of damage. Germ cells are especially vulnerable to RS during periods of rapid proliferation, including expansion of PGCs during embryogenesis. This is exemplified by remarkable depletion of PGCs in mouse mutants of FA genes [18]. The proliferation of SSCs over the lifetime of a male is another source of DNA replication-associated mutations and likely contributes to the increased incidence of mutations in aging males [19, 20].

DNA replication in S phase begins asynchronously at multiple replication origins along chromosomes. In late mitosis to early G1 phase, replication origins are loaded with several proteins that ultimately constitute part of the “replisome.” A key component is the heterohexameric MCM2-7 replicative DNA helicase, consisting of the <u>M</u>ini<u>C</u>hromosome <u>M</u>aintenance proteins MCM2, MCM3, MCM4, MCM5, MCM6 and MCM7 [21, 22]. This collection of proteins bound to replication origins constitute the “pre-replicative complex” (pre-RC). The formation of pre-RCs is termed origin “licensing,” and this allows origins to gain competency for a single round of DNA synthesis. Upon entry into S phase, additional factors including DNA polymerase load onto and activate the replisome [23–25]. Bidirectional DNA replication commences, and the progressing replication “forks” continue until they encounter another fork, prompting removal of the replisomes from the duplicated DNA tract [26, 27]. One of the mechanisms for rescuing collapsed forks is the activation of nearby “dormant” (a.k.a. “backup”) replication origins [15] that complete DNA replication gaps. Depletion of dormant origins can lead to RS and genomic instability [28–31].

To investigate how RS affects the germline, we characterized fertility parameters in *Mcm4^Chaos3^* mice that exhibit elevated genomic instability due to a point mutation in *Mcm4*, residing at the MCM4:MCM6 interface, that destabilizes the MCM2–7 complex [32, 33]. These mice have a pronounced increase in spontaneous DNA damage and females are highly prone to mammary adenocarcinoma [32, 34], and when combined with heterozygosity for other Mcm genes, can cause various developmental defects [35–37]. Although homozygous *Mcm4^Chaos3^* males and females are fertile, we report that females experience premature ovarian insufficiency in the form of decreased litter sizes with age and a decreased ovarian reserve. Additionally, mutant spermatocytes exhibited an elevation of meiotic metaphase I arrest and abnormal markers of DNA damage in late prophase I, suggesting that MCMs either have a function(s) distinct from DNA replication in meiosis, or that earlier replication defects in spermatogonia impact the reductional meiotic division.

## RESULTS

### Female mice with chronic replication stress have reduced fertility and a diminished ovarian reserve

To investigate whether replication stress–induced genomic instability has any impact upon fertility, *Mcm4^Chaos3/Chaos3^* and *Mcm4^Chaos3/+^* females (hereafter, *Chaos3* will be abbreviated as “C3”) were paired with wild-type males in continuous breeding trials for up to 10 months (after which mammary tumors typically begin to arise [32]). While *Mcm4^C3/C3^* females were initially fertile, their cumulative litter production plateaued earlier than heterozygotes, indicating reduced reproductive lifespan (Fig. 1A). The progressive decline in fecundity became particularly evident after ∼18 weeks of continuous breeding, with many homozygotes ceasing to have litters after that point (Fig. 1). On average, *Mcm4^C3/C3^* females produced a total of 6.3 litters, compared to 8.7 litters by *Mcm4^C3/+^* females, but the number of pups per litter was not significantly different (Fig. 1B).

**Figure 1.**
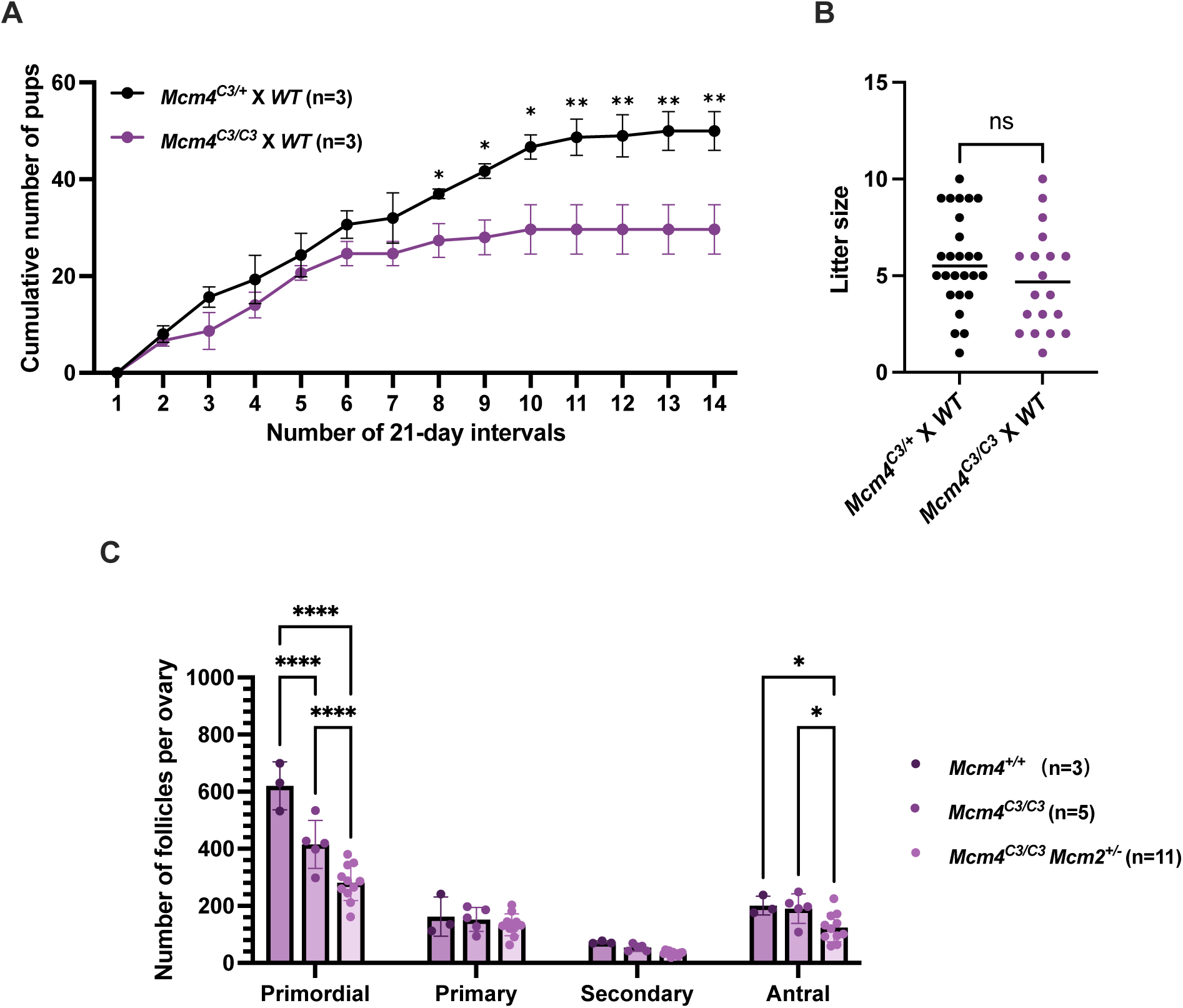
Replication stress-induced genomic instability reduces female fecundity and depletes the ovarian reserve. (A) Cumulative pup production at 21 day intervals over 10 months of continuous mating of females to WT males. Dots represent the mean and whiskers represent ± SD. Asterisks indicate significant differences at the indicated time points. Groups were compared at each time point using two-tailed unpaired Welch’s t tests. P values were unadjusted for multiple comparisons (* *P* < 0.05, ** *P* < 0.01). (B) Individual litter sizes from the matings in Panel (A). Each dot represents one litter and litters from three breeding pairs per genotype were pooled. Horizontal lines mark the median. Litter sizes were compared between genotypes using a two-tailed unpaired Student’s t test, treating each litter as one observation. (C) Histological quantification of primordial, primary, secondary, and antral follicles in ovaries from 2-month-old mice. Bars show mean ± SD, and each dot represents one ovary from one mouse. Genotypes were compared within each follicle stage using Tukey’s multiple comparisons test following ordinary two-way ANOVA. Significance labels are based on adjusted P values (ns, *P* ≥ 0.05, * *P* < 0.05, ** *P* < 0.01, *** *P* < 0.001, and **** *P* < 0.0001).

One potential cause of premature fertility loss is ovarian insufficiency. Accordingly, we examined the follicle content in young (2 month old) adults of the following genotypes: WT, *Mcm4^C3/C3^*, and *Mcm4^C3/C3^ Mcm2^+/-^*. The latter is a semi-lethal genotype with exacerbated replication stress and other phenotypes including accelerated cancer onset and runting [37]. Histological analysis revealed that both *Mcm4^C3/C3^* and *Mcm4^C3/C3^ Mcm2^+/-^* females had significantly fewer total follicles compared to wild-type (Fig. 1C). The decreases were especially prominent in the primordial follicle pool: *Mcm4^C3/C3^* and *Mcm4^C3/C3^ Mcm2^+/-^* ovaries showed reductions of 33% and 54%, respectively, relative to wild-type (Fig. 1C). Growing follicles (primary, secondary, and antral stages) were also moderately reduced in the *Mcm4^C3/C3^ Mcm2^+/-^* females (Fig. 1C). Together, these findings demonstrate a substantial impact of chronic replication stress upon the ovarian reserve.

To determine if the diminished ovarian reserve was traceable to a deficit in the PGC pool, we performed whole-mount immunofluorescence staining of E14.5 female gonads using GCNA (TRA98), a marker of germ cell nuclei [38]. E14.5 marks the transition into meiotic initiation in females, a developmental stage at which PGCs have completed their final round of DNA replication and begin to enter meiotic prophase I. Observations of Z-slices revealed no gross differences in germ cell distribution across genotypes (Fig. 2A). Quantification of GCNA-positive cells showed lower, but not statistically significant, total germ cell numbers in mutants compared to WT (Fig. 2B), indicating that early germ cell proliferation or survival is not substantially affected by MCM deficiencies at this developmental stage.

**Figure 2.**
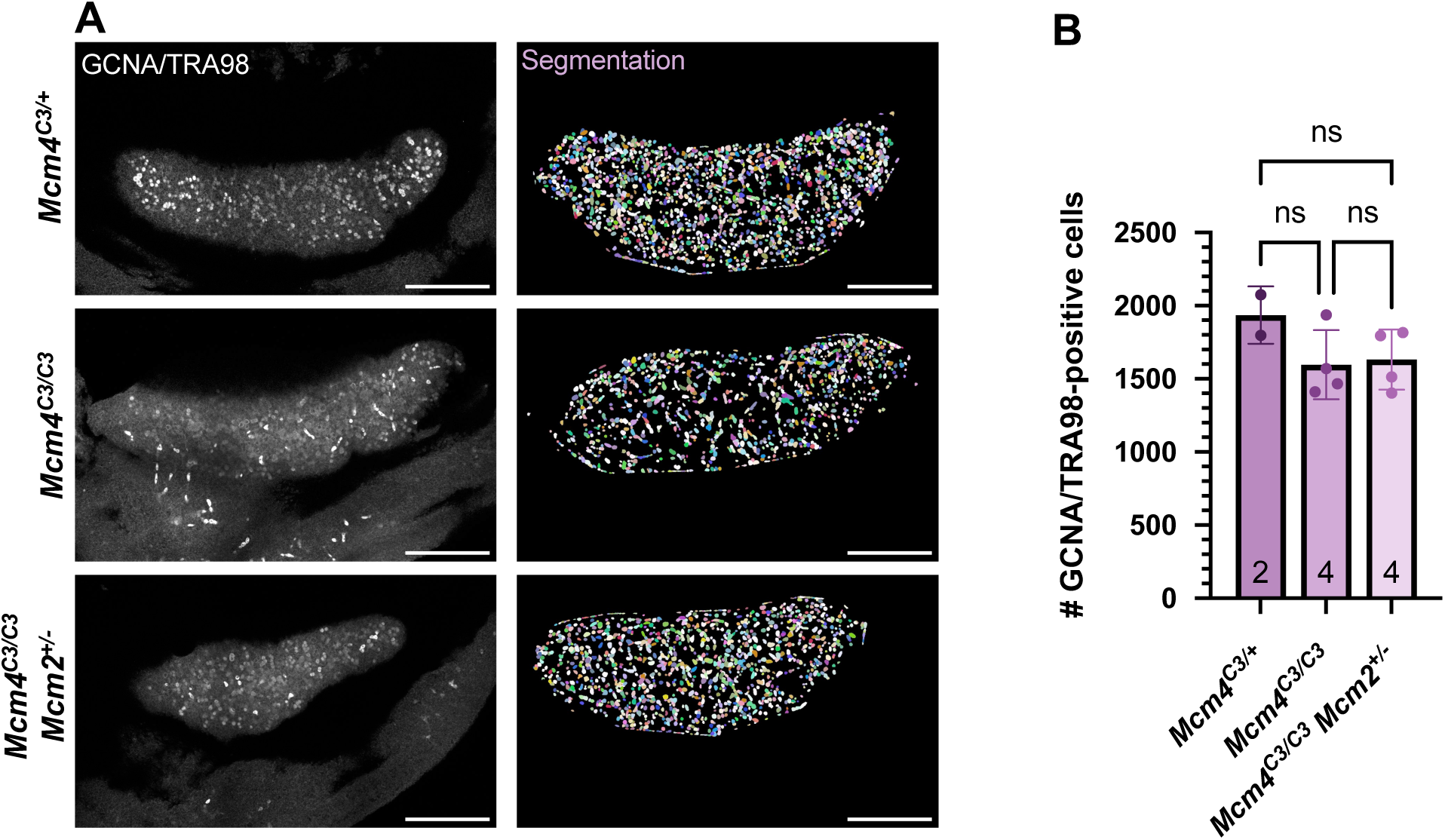
Germ cells are not significantly depleted in mutant embryonic female gonads. (A) Representative whole-mount GCNA/TRA98 immunofluorescence images of E14.5 female gonads from embryos of the indicated genotypes. The left column shows single optical sections, and the right column shows StarDist [48] segmentation of maximum-intensity projections from the corresponding gonadal z-stacks. The optical sections are shown for visual comparison and do not represent overall gonad size. Scale bars, 200 µm.(B) GCNA/TRA98-positive nuclei were counted using StarDist on maximum-intensity projections of the full gonadal z-stacks. Each dot represents one gonad. Bars show mean ± SD, and numbers within the bars indicate the number of gonads analyzed per genotype. Genotypes were compared by ordinary one-way ANOVA followed by Šídák’s multiple comparisons test. ns, adjusted P ≥ 0.05.

### MCM-deficient male mice have oligospermia and exhibit meiosis defects and elevated germ cell apoptosis

Mouse spermatogenesis occurs in highly orchestrated regional waves along the seminiferous epithelium, enabling analysis of germ cell defects at distinct developmental stages. To assess the impact of replication stress on spermatogenesis, testes from WT, *Mcm4^C3/C3^*, and *Mcm4^C3/C3^ Mcm2^+/-^* genotypes were collected at two months of age. Body and testis weights were comparable between WT and *Mcm4^C3/C3^* animals (Fig. 3A–C), but sperm concentrations in the latter were 24% lower than wild-type (Fig. 3D). Nevertheless, mating trials confirmed that this reduction did not impair fertility (Fig. S1). *Mcm4^C3/C3^ Mcm2^+/-^* males exhibited more severe phenotypes. These males had significantly reduced body weight and testis mass compared to both WT and *Mcm4^C3/C3^*, consistent with a previous report [37]. Interestingly, the testis-to-body weight ratio was slightly increased (Fig. 1C), reflecting disproportionate somatic growth restriction. These *Mcm4^C3/C3^ Mcm2^+/-^* males were more severely oligospermic; epididymal sperm counts were decreased by 71% relative to wild-type (Fig. 3D). Due to their shortened lifespan, they could not be evaluated in long-term fertility trials.

**Figure 3.**
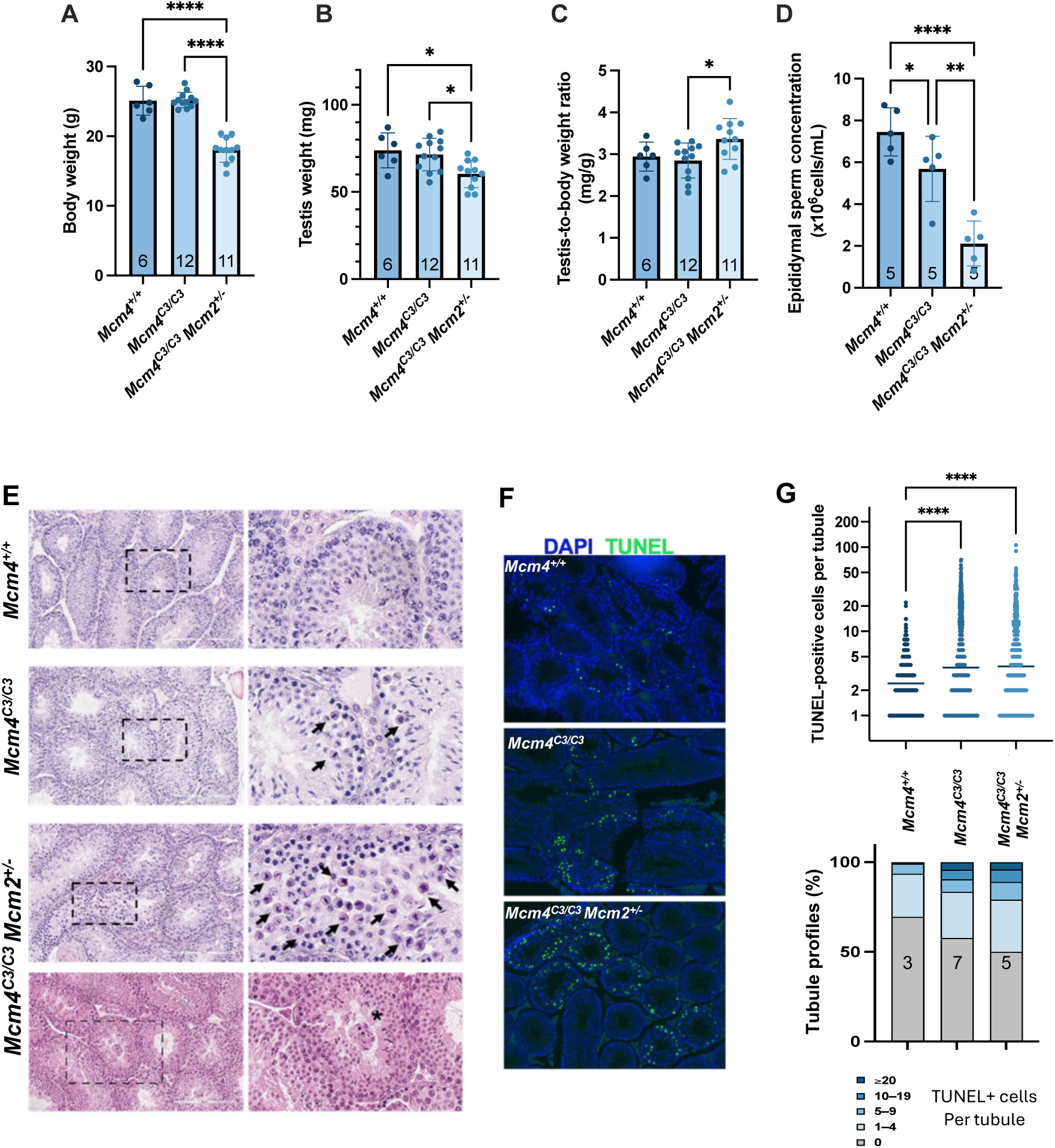
Male mice with compound MCM deficiency exhibit spermatogenesis defects and elevated apoptosis. (A) Body weights, (B) testis weights, (C) testis-to-body weight ratios, and (D) epididymal sperm counts of males with indicated genotypes. For A-D, each dot represents one mouse, and bars show mean ± SD. Genotypes were compared by ordinary one-way ANOVA followed by Tukey’s multiple comparisons test for A–C and the Holm–Šídák multiple comparisons test for D. Asterisks indicate adjusted *P* values (* *P* < 0.05, ** *P* < 0.01, *** *P* < 0.001, and **** *P* < 0.0001). For B and C, left and right testis weights were averaged for each mouse when both measurements were available. (E) H&E-stained testis sections. Mutant seminiferous tubules contained spermatocytes appearing to be arrested in metaphase-arrested (black arrows). Some tubules exhibited germ cell sloughing (asterisk in magnification, bottom right panel; also see Fig. S2). (F) Representative TUNEL staining of testis sections from two-month-old mice of the indicated genotypes. (G) Top panel: Distribution of TUNEL-positive cell counts per seminiferous tubule. Each dot represents one tubule with at least one TUNEL-positive cell. Counts are displayed on a log_10_ y-axis.The numbers of tubules plotted were 334 (3 WT), 1,211 (7 mutants), and 808 (5 compound-mutants). Horizontal black line indicates the mean for each genotype. Raw tubule counts were pooled by genotype and compared using ordinary one-way ANOVA followed by Tukey’s multiple comparisons test. Bottom panel: Stacked bars show the percentage of seminiferous tubule profiles in each genotype. Profiles were grouped by the number of TUNEL-positive cells in a tubule section (numbers of mice are indicated in bars).

To explore the basis for reduced sperm production, we performed histological examination of testes sections. Whereas the seminiferous tubules of WT males displayed characteristic staging of well-organized spermatogenic cell layers, the testes of both mutant genotypes contained substantial numbers of what appeared to be metaphase I-arrested spermatocytes characterized by condensed chromosomes aligned in the central plane of the nucleus (Fig. 3E). Additionally, a subset of *Mcm4^C3/C3^ Mcm2^+/-^* seminiferous tubule cross-sections exhibited germ cell sloughing, characterized by the presence of loosely-associated clusters of morphologically abnormal cells or degenerated cell fragments within the lumen, a phenotype not observed in either WT or *Mcm4^C3/C3^* testes (Figs. 3E; S2).

To determine if the histological defects were associated with programmed cell death or elevated DNA damage, TUNEL staining was performed on testis sections from two-month-old mice of mutant genotypes. TUNEL detects DNA strand breaks by labeling free 3′-OH termini using terminal deoxynucleotidyl transferase (TdT), which are abundant in cells undergoing programmed cell death. TUNEL-positive germ cells were rarely observed in WT testes but were markedly and significantly increased in both *Mcm4^C3/C3^* and *Mcm4^C3/C3^ Mcm2^+/-^* testes (Fig. 3F-G).

The histology and immunohistochemistry indicated that the pyknotic and TUNEL-positive cells were spermatocytes. A major cause of spermatocyte elimination is activation of the pachytene checkpoint that detects meiosis errors, particularly failure of chromosome synapsis or repair of genetically programmed (meiotic) DSBs [7]. Accordingly, we next examined markers of meiotic DSB repair and synapsis by immunolabeling surface-spread chromosomes with diagnostic markers. In control and mutant genotypes. We did not observe failure of homologous chromosome synapsis in pachynema (Fig. 4a) or defective repair of meiotic DSBs as indicated by the absence of persistent RAD51 foci (Fig. S3). However, staining for phosphorylated histone H2AX (γH2AX) – an indicator of DNA damage - revealed the presence of unusual “flares” extending tangentially from synaptonemal complex (SC) axes in both pachytene and diplotene nuclei. These flares coincided with foci of the ssDNA binding protein complex RPA (replication protein A) in both late pachytene and diplotene spermatocytes (Fig. 4a,b), but not RAD51 (Fig. S3). Significantly more spermatocytes contained these RPA+ flares in both mutant genotypes than controls (Fig. 4c). For example, whereas only ∼2% of WT diplotene nuclei contained a flare, > 60% of *Mcm4^C3/C3^* and *Mcm4^C3/C3^ Mcm2^+/-^* diplotene nuclei had 1 or more flares (P <0.0001, Fisher’s exact test; Suppl. Data). Additionally, substantial numbers of mutant (but not WT) pachytene spermatocytes had 5-10 flares. The number of RPA foci declined from pachynema to diplonema (Fig. 4c), suggesting that either cells containing such defects were eliminated during this time, or that the damage was repaired in a subset of spermatocytes.

**Figure 4.**
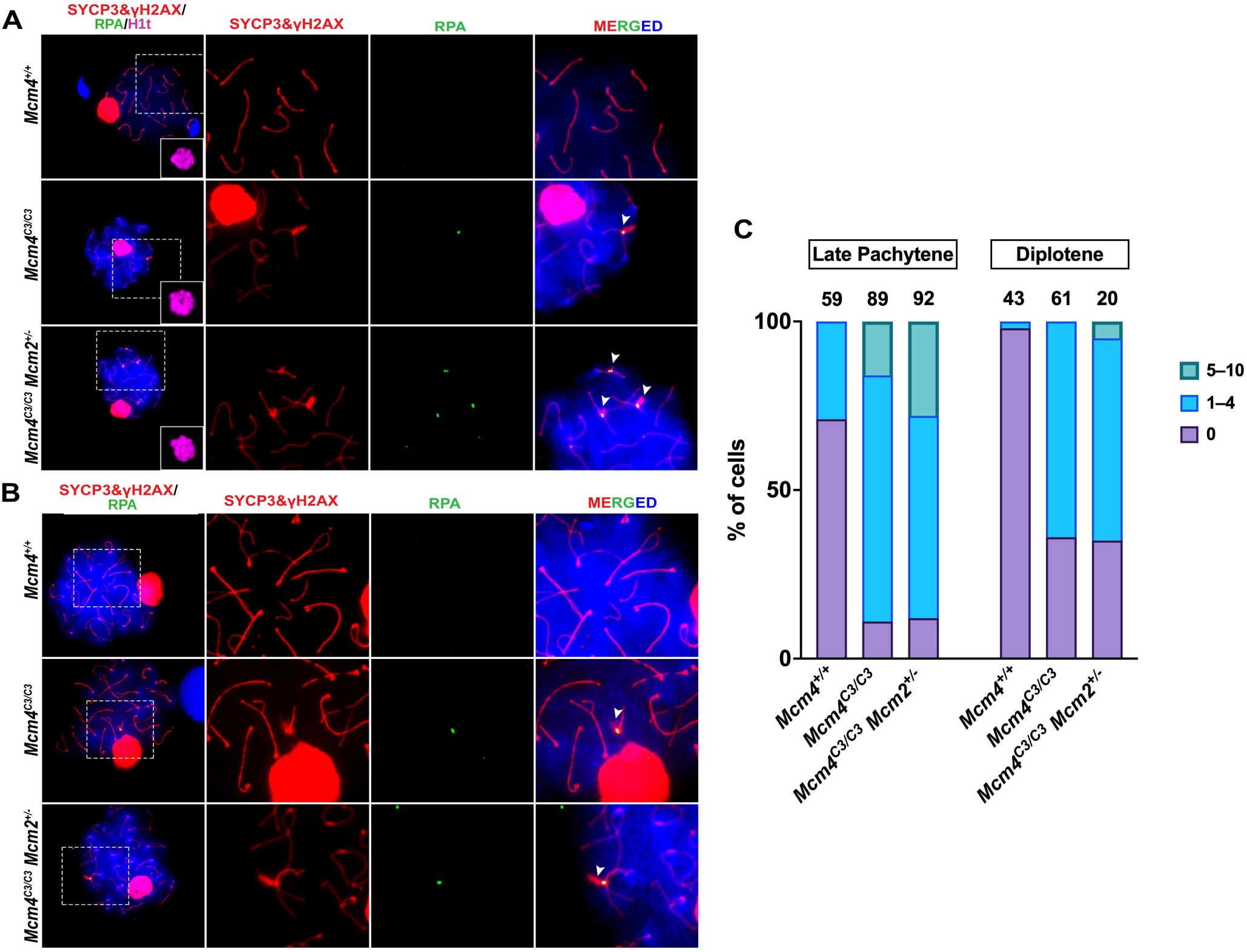
Late prophase I MCM-deficient spermatocytes exhibit DNA damage marked by RPA. Representative images of RPA, γH2AX, SYCP3 and DAPI labelled surface-spread chromosomes of late pachytene (A) and diplotene (B) spermatocytes. Dashed boxes in the left panels indicate the regions shown magnified to the right. Insets in A show nuclear H1t staining, a marker of late pachynema. White arrowheads indicate RPA foci on the synaptonemal complex axes at sites of γH2AX flares. C) Quantification of RPA foci per nucleus (0, 1–4, or 5–10) in late pachytene and diplotene spermatocytes of the indicated genotypes. Numbers above the bars indicate the number of spermatocytes quantified.

## DISCUSSION

Each member of MCM2–7 complex is essential for DNA replication and thus viability. As mentioned earlier, genomic instability caused by sublethal Mcm2-7 genotypes causes phenotypes in mice and humans that include stem cell depletion, developmental abnormalities, immunological defects, and cancer susceptibility [35, 37, 39–41]. In this study, we demonstrate that reduced MCM activity in mice causes several reproductive phenotypes, the most surprising of which included defects in late prophase I of meiosis, well after the final round of genome replication.

Because meiotic cells do not undergo genome-wide DNA replication, we initially hypothesized that defects in a shared progenitor population of both sexes (i.e., PGCs) might underlie the phenotypes. However, the PGC pool was not significantly depleted, raising the possibility that defective premeiotic DNA replication generates lesions in under-replicated regions, triggering meiocyte elimination by activation of the DNA damage checkpoint. This checkpoint typically operates during the pachynema in response to unrepaired programmed DSBs or asynapsis of homologous chromosomes [7]. However, our observations of apparent metaphase I (MI) arrest of spermatocytes indicates that not all were eliminated by the pachytene checkpoint.

Analysis of meiotic chromosomes revealed that mutant spermatocytes were not defective in meiotic DSB repair or synapsis, but most late prophase I nuclei had a modest number (1-10) of localized γH2AX flares marked by the ssDNA binding complex RPA, but not the RAD51 recombinase. Given the lack of any known role of MCMs in DNA repair or meiotic DNA synthesis, we hypothesize that defects in premeiotic replication from MCM deficiency caused some degree of incompletely replicated regions that persist into meiotic entry as ssDNA. As indicated earlier, there were fewer RPA foci in diplonema than late pachynema (Fig. 4c), suggesting either some degree of repair or cell death during the pachytene-to-diplotene transition, the latter possibly reflected by the elevated TUNEL staining in mutant seminiferous tubules (Fig. 3f,g). However, we did not determine which stages of spermatocytes were TUNEL positive, which is difficult because the pattern is sporadic and non-uniform. Some may have undergone elimination by the pachytene checkpoint, whereas others bearing flares may either proceed through MI or undergo death as late as metaphase (Fig. 3e). The reduced ovarian reserve in mutant females is suggestive of checkpoint mediated elimination in pachynema, prior to folliculogenesis [7], possibly in combination with a low level of PGC loss.

The notion that compromised replicative helicase function during premeiotic replication propagates chromosomal defects into meiotic prophase I has no precedent in mice. However, there is a report that in the worm *Caenorhabditis elegans*, mutation of a gene called Abnormal Transition Zone 1 (*atz-1*) impairs premeiotic DNA replication and oocyte development, causing RS as indicated by activation of checkpoint kinase 1 (*chk-1*) [42, 43], a well-known response to replication fork errors [44, 45]. Future experiments examining possible checkpoint pathways and premeiotic replication errors will be required to clarify the mechanisms underlying the relationship between replication stress and defects in meiosis, and the stages at which germ cells are depleted.

## Materials and Methods

### Animal husbandry

All procedures involving mice were conducted in accordance with guidelines approved by Cornell University’s Institutional Animal Care and Use Committee (IACUC, protocol #2004-0038). Breeding and experimental manipulations were carried out in a single room within the same animal facility.

### Fertility assessment

To evaluate fertility during aging, *Mcm4^C3/C3^* and *Mcm4^C3/+^* female littermates congenic on the C3HeB/FeJ background were housed with wild-type C3H males continuously for up to 10 months. Breeding was terminated at this time, before the expected onset of tumor formation in mutant animal females. The number of litters and total pups born per female were recorded.

### Ovarian histology and follicle quantification

Ovaries or testes were fixed in Bouin’s solution overnight, washed in 70% ethanol, paraffin-embedded, and serial sectioned at 6 µm. The slides were deparaffinized in xylene, rehydrated through a graded ethanol series, and rinsed in tap water. Slides were stained with filtered Harris hematoxylin for 3 minutes, dehydrated in acid alcohol, and blued in Scott’s tap water substitute (Leica). After rinsing, sections were counterstained with Eosin Y, dehydrated, cleared in xylene, and coverslipped with a xylene-based mounting medium. For quantification, every fifth section was analyzed, and follicles with an oocyte nucleus were categorized by developmental stage (primordial, primary, secondary, and antral).

### TUNEL Staining

Paraffin-embedded testis sections were processed for TUNEL staining using the DeadEnd™ Fluorometric TUNEL System (Promega, G3250) to detect apoptotic germ cells. Sections were deparaffinized in xylene and rehydrated through a graded ethanol series (100%, 95%, 85%, 70%, and 50%), followed by washes in 0.85% NaCl and PBS. Tissues were fixed in 4% formaldehyde in PBS for 15 minutes, washed in PBS, and permeabilized with 20 µg/ml Proteinase K for 8–10 minutes at room temperature. After an additional fixation step and PBS wash, slides were equilibrated in Equilibration Buffer for 5–10 minutes, then incubated with TdT reaction mix at 37°C for 60 minutes in a humidified chamber, protected from light. The reaction was stopped with 2X SSC, and slides were washed in PBS, and counterstained with DAPI.

### Epididymal sperm counts

The cauda epididymides were dissected and minced into small fragments in 2mL of PBS. Sperm were allowed to swim into the buffer for 15 min at 37°. The sperm were diluted in PBS, incubated for 1 min at 60°, and then counted with a hematocytometer.

### Whole mount staining and imaging

Fetal ovaries were dissected and post-fixed in 4% PFA at 4° overnight. Immunolabeling with rat anti-TRA98 antibody (Abcam 82527) was performed as described [46], and imaged on a Zeiss LSM880 confocal multiphoton microscope. Images were analyzed in ImageJ.

### Meiotic chromosome spreads and immunolabeling

Meiotic prophase I surface spreads were prepared as described previously [47]. Briefly, the testes were removed and decapsulated in hypotonic sucrose extraction buffer (50 mM sucrose, 17 mM citrate, 30 mM Tris, 5 mM EDTA, 0.5 mM DTT, 0.1 mM PMSF, pH 8.2–8.4) and left on ice for 1 h. Tubules were chopped on glass depression slides in a bubble of 0.03% sucrose and added to slides coated in 1% paraformaldehyde (PFA; pH 9.2, 0.15% Triton X-100). The slides were slow dried and subjected to immunofluorescence analysis.

For immunolabeling, the slides were incubated for 45 min. at RT with sterile filtered antibody dilution buffer (ADB) containing 10 ml normal goat serum, 3 g bovine serum albumin, 250 μL of 20% Triton X-100 and 90 mL PBS, then incubated overnight with ADB diluted primary antibodies (mouse anti-SYCP3, Abcam Ab97672, 1:500; mouse anti-γH2AX (Millipore, 16-193; 1:1,000; guinea pig anti-H1t, a gift from MA Handel; rabbit anti-RPA2, gift from P. Jeremy Wang, custom, 1:500; rabbit anti-RAD51 (Millipore Sigma, PC130; 1:500) in a humidified chamber at 4 °C. After washing in ADB, the slides were incubated at 37 °C for 30 min with species-appropriate secondary antibodies (goat anti-mouse IgG 488, Invitrogen, A11001; goat anti-rabbit IgG 594, Invitrogen, A11012; goat anti-guinea pig IgG 549, Invitrogen, A11076), then incubated at 37°C for 5 min with 500 ng/mL of DAPI and mounted.

## Supporting information

Suppl Data and stats

## Acknowledgements

This work was supported by grants P50HD096723, R01HD082568 and P50HD104454 from the National Institute of Child Health and Human Development. The authors thank Jeremy Wang, Paula Cohen and MA Handel for antibodies.

