## Supplementary material for "Deficiency of MCM replicative helicase components perturbs gametogenesis in mice": Suppl Figs 1-3

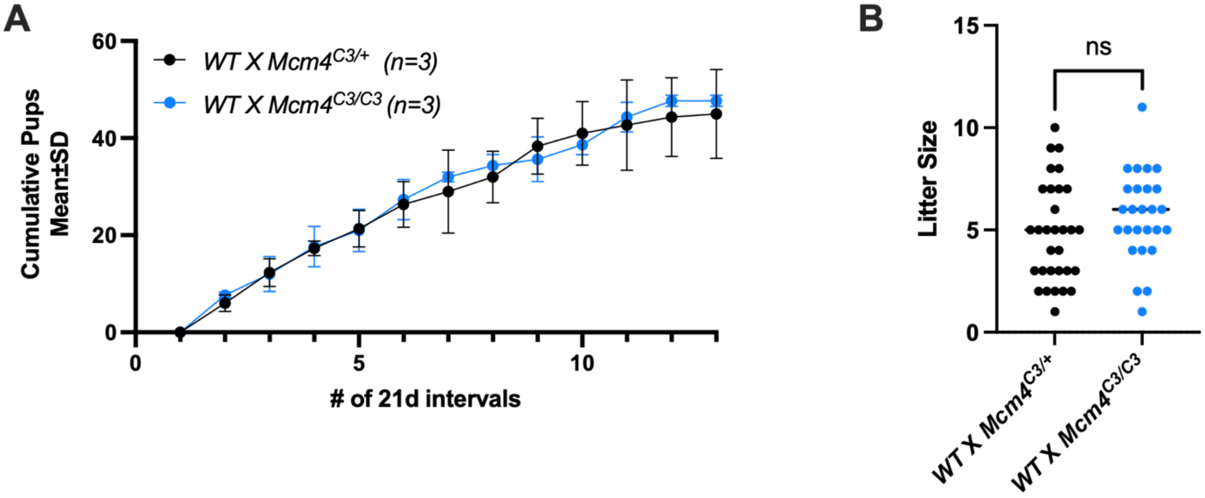


**Figure S1. $Mcm4^{C3/C3}$ males exhibit normal fertility despite a modest reduction in sperm count.** (A) Cumulative number of litters produced over 10 months in continuous mating trials, with wild-type females paired with either $Mcm4^{C3/+}$ or $Mcm4^{C3/C3}$ males. Litters were recorded every 21 days. No significant difference was observed in reproductive output between genotypes. (B) Litter size from each mating pair, plotted as individual data points. $Mcm4^{C3/C3}$ males sire litters of similar size to heterozygous littermates. Statistical analysis was performed using Student’s t-test.

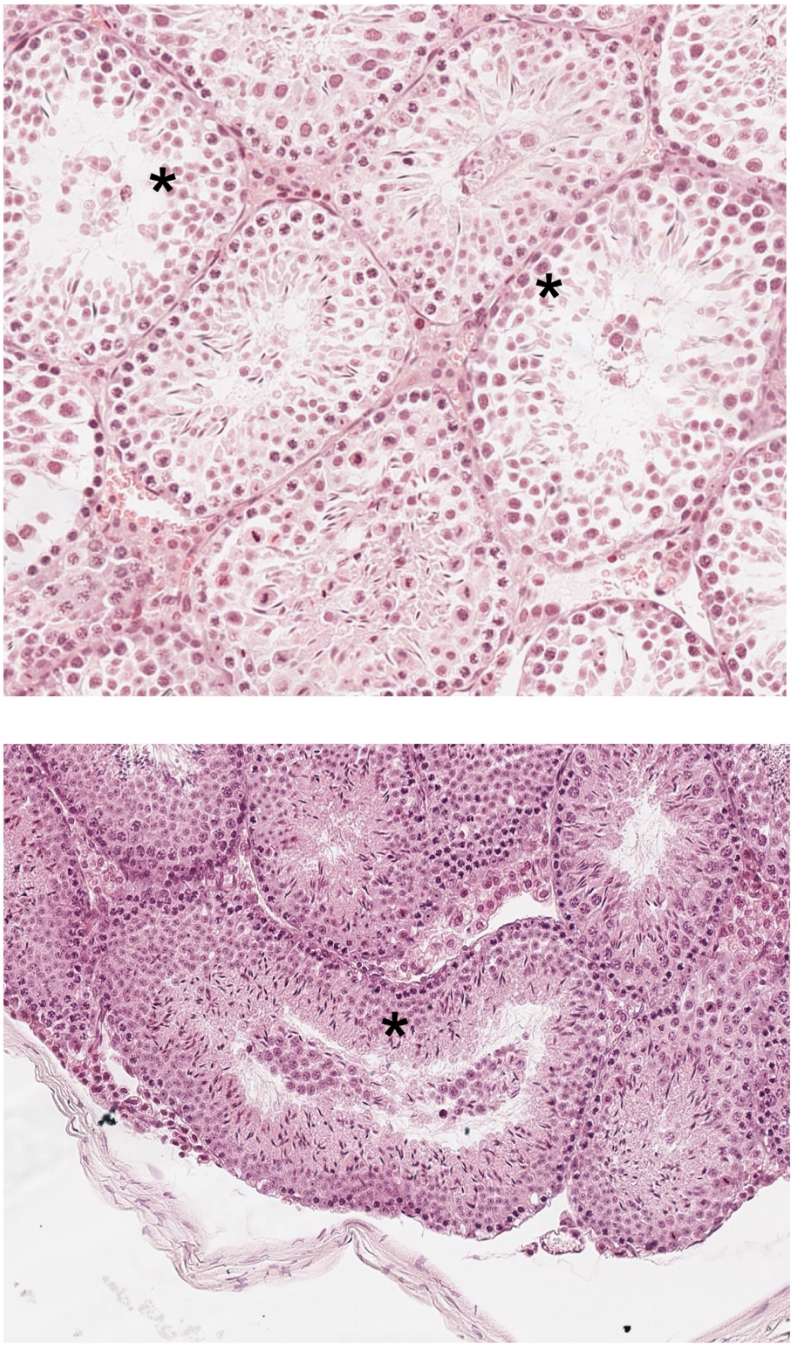


**Figure S2. Additional examples of germ cell sloughing in $Mcm4^{C3/C3}$ $Mcm2^{+/-}$ testes.**

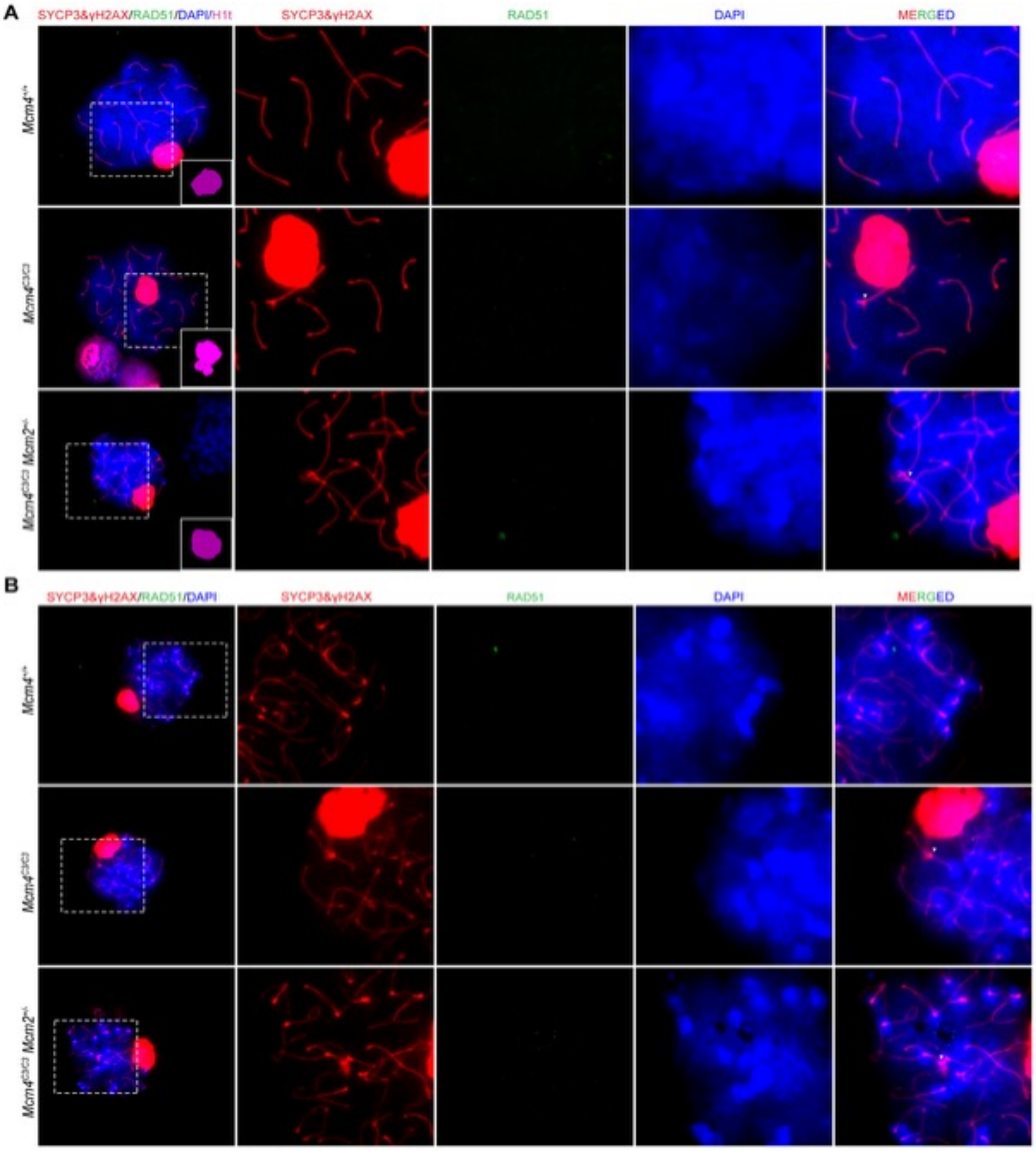


**Figure S3. RAD51 does not colocalize with the γH2AX-marked axial flares in MCM-deficient spermatocytes.** Representative images of meiotic chromosome spreads from $Mcm4^{+/+}$, $Mcm4^{c3/c3}$ and $Mcm4^{c3/c3}$ $Mcm2^{+/-}$ males, immunostained for RAD51 (green), γH2AX and SYCP3 (red), with nuclei counterstained with DAPI (blue). A) Pachytene spermatocytes. Insets show nuclear H1t staining, a marker of late pachynema. B) Diplotene spermatocytes. In each row, the leftmost panel shows the merged full-cell image, and the dashed box indicates the region magnified in the four panels to the right (SYCP3 & γH2AX, red; RAD51, green; DAPI, blue; merged). White arrowheads indicate γH2AX flares. RAD51 foci did not colocalize with the γH2AX-positive flares in any genotype at either sta
